# Iterative Subtraction Independent Component Analysis (IS-ICA): An advanced method for thoroughly mapping brain networks from fMRI data

**DOI:** 10.64898/2026.12.28.777209

**Authors:** Qiqi Han, Guoqiang Hu, Fengyu Cong

## Abstract

Independent component analysis (ICA) is widely used in fMRI data processing. Principal component analysis (PCA) is an essential prerequisite for ICA. If the underlying data structure is approximately low-rank, PCA can in principle achieve near-optimal dimensionality reduction. However, this low-rank assumption is typically violated in fMRI data, where the signal exhibits complex spatial and temporal structure. Consequently, PCA can lead to a loss of source signal information, resulting in limited estimation accuracy and incomplete network extraction in conventional ICA. To overcome this limitation, this study proposes an iterative subtraction ICA (IS-ICA) method. To address the issue of estimation inaccuracy caused by source signal loss, we introduce a randomly partitioned and concatenated ICA (RPC-ICA) method. This method replaces the PCA operation by dividing the data matrix into blocks and applying ICA with reference iteratively to each block, which progressively enhances estimation accuracy. To recover those low-energy components that are discarded by PCA and consequently remain unestimated in conventional ICA, IS-ICA iteratively subtracts from the data matrix the highly reproducible components identified by RPC-ICA, after which the updated matrix is reprocessed to facilitate the estimation of components with relatively lower energy. We further compared IS-ICA with conventional ICA. Results indicate that: (1) IS-ICA estimates more brain networks with higher accuracy, cleaner spatial mapping, and reduced noise; (2) IS-ICA estimates components with stronger non-Gaussian characteristics while demonstrating robustness against variations in visualization threshold, model order, and signal-to-noise ratio of the data; and (3) the networks extracted by IS-ICA contain more disease-specific functional information.

## 1. Introduction

Functional magnetic resonance imaging (fMRI) maps human brain function by measuring blood oxygen level-dependent (BOLD) signals. Its non-invasiveness and high spatial resolution give it a distinct advantage over other neuroimaging modalities (Li et al., 2009). The accurate construction of brain functional networks can provide deeper insights into the complex interactions and communication within the brain. For this purpose, analytical methods based on fMRI are generally categorized into two types: hypothesis-driven and data-driven methods (Li et al., 2009; Wang et al., 2021). In data-driven methods, independent component analysis (ICA), especially spatial group ICA, is widely used for mapping these brain networks (Beckmann and Smith, 2004a; Calhoun et al., 2001a).

A fundamental challenge in ICA is the absence of clear and unified criteria for selecting the model order (Beckmann, 2012). This choice critically influences the analysis outcomes: if the model order is set too low, the accuracy of the spatial distribution of components estimated by ICA may be compromised; whereas increasing the model order beyond the true level may lead to the over-segmentation of certain functional brain networks (Abou-Elseoud et al., 2010; Kuang et al., 2018). Crucially, the model order is intrinsically determined by a preceding PCA step. However, due to the inherent complexity of fMRI data, applying PCA can result in a loss of source signal information, leading to inaccurate estimations. To address this concern, we further verify this analysis using both simulation and in-vivo fMRI data. Results demonstrate that, even if the true model order is known, existing ICA algorithms may still fail to estimate all components accurately.

PCA serves as an essential data-reduction step before ICA, primarily to reduce computational memory requirements. GIFT (Calhoun et al., 2001b) and MELODIC (Smith et al., 2004) are two widely used toolboxes for ICA in fMRI data processing. Both employ group PCA, which involves a two-stage process: subject-level PCA is first performed on each subject for data reduction, followed by a group-level PCA on the temporally concatenated reduced data for all subjects. Based on this framework, Subsampled time PCA (STP) in the GIFT toolbox and MELODIC’s Incremental group-PCA (MIGP) have been proposed. To accelerate the group-level PCA step, the subspace iteration method performs explicit orthogonalization of the subspace during each iteration, thus enabling the parallel estimation of multiple components from the data, such as multi-power iteration (MPOWIT) of GIFT toolbox and small memory iterative group PCA (SMIG) of MELODIC toolbox (Calhoun et al., 2015; Rachakonda et al., 2016). Despite these methodological differences, the application of PCA before ICA is indispensable. However, this essential step inevitably results in a loss of source signal information. Consequently, a new approach is required to reduce computational memory demands without losing source signal information.

In light of this limitation, we propose a novel group ICA framework for fMRI data, referred to as iterative subtraction ICA (IS-ICA). Unlike conventional ICA, our method iteratively subtracts well-estimated components from the fMRI data, thereby enabling the estimation of more highly repeatable components. Moreover, it replaces the PCA step with a block-wise matrix processing strategy. These blocks are then merged using the ICA with reference (ICA-R) algorithm. This integration improves the accuracy of the final results. Then, we validate IS-ICA through simulations and in-vivo fMRI data. Simulations demonstrate that PCA causes significant signal loss and show the superiority of IS-ICA over conventional ICA. We further evaluate the performance on two fMRI datasets: one comprising 373 healthy subjects from the Human Connectome Project (HCP) (Van Essen et al., 2013) and the other comprising 535 subjects from Autism Brain Imaging Data Exchange II (ABIDE II) (Di Martino et al., 2017).

## 2. Materials and Methods

In practical fMRI data processing, the ICA algorithm typically assumes a positive-definite mixing matrix. This means the number of observed signals is assumed to equal the number of source signals. However, fMRI data generally contain more observed signals (time points) than source signals. Therefore, PCA and model order selection are applied to reduce dimensionality. These steps project the data into signal space and noise space. The signal space is then assumed to satisfy the requirements of positive definiteness. However, the intrinsic complexity of fMRI data precludes a binary decomposition into purely signal space and noise space via PCA. Therefore, a new method is required that ensures the positive-definite condition of the ICA algorithm without losing source signal information. To this end, we propose the IS-ICA algorithm.

### 2.1. Iterative subtraction ICA

To increase the number of effective estimated components and improve the accuracy of the estimation results, we propose a group analysis method applied to fMRI data, termed IS-ICA. The goal of the IS-ICA algorithm is to estimate independent brain network components from fMRI data, which aligns with the objective of conventional ICA. When applying ICA to decompose fMRI data, it is assumed that the acquired fMRI data is a linear mixture of multiple independent brain networks and artifacts (noise). Theoretically, the ICA algorithm can separate artifacts from brain network signals and extract each independent brain network. The fMRI data to be decomposed is represented by **X** ∈ ℝ ^*T*×*V*^. *T* represents the number of time points when all subjects’ fMRI data are temporally concatenated. *V* represents the number of voxels. The flowchart of the IS-ICA algorithm is shown in Fig. 1. It consists of the following four stages:

**Fig. 1.**
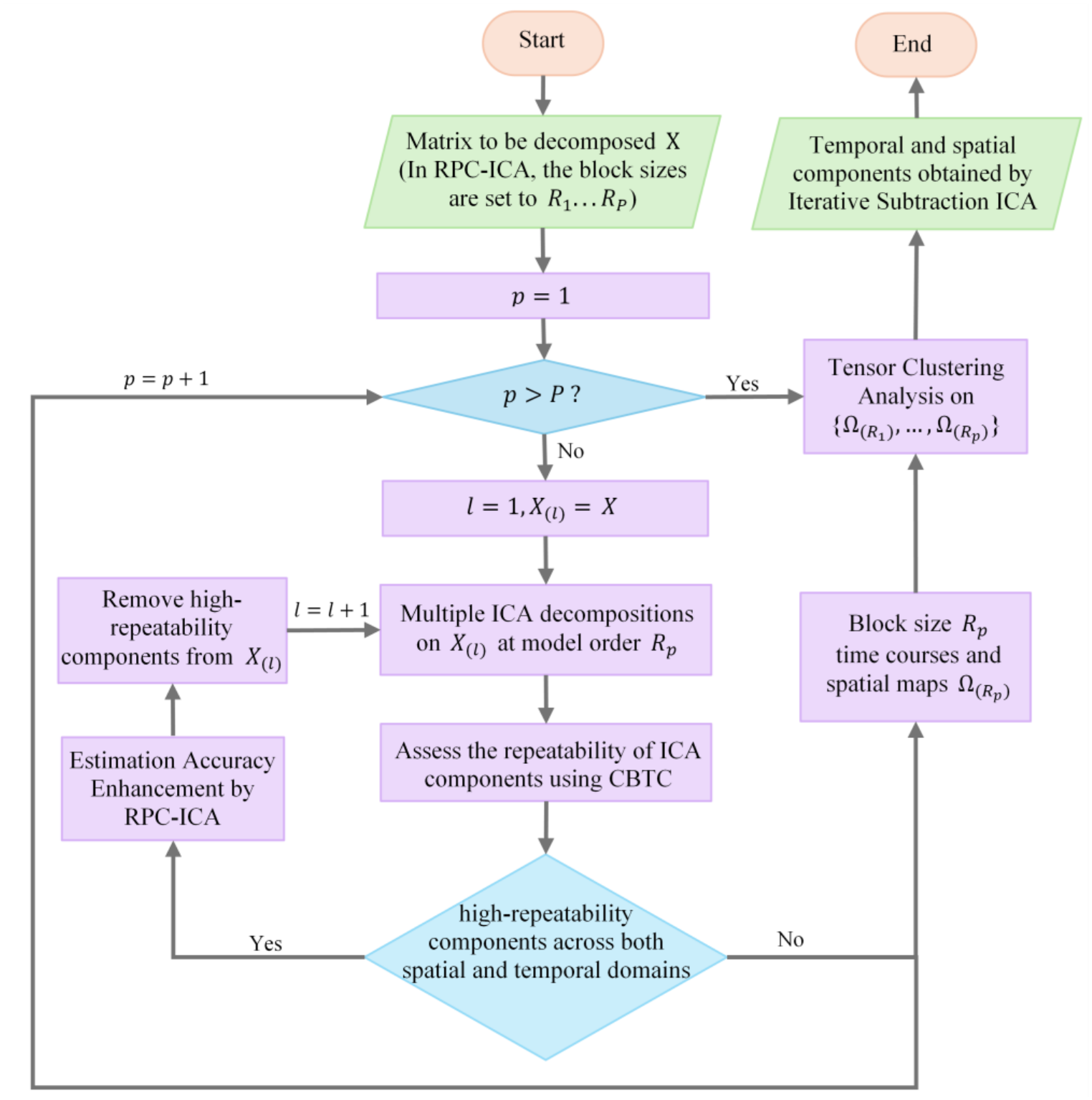
Flowchart of Iterative subtraction ICA algorithm. CBTC, correlation-based tensor clustering; RPC-ICA, randomly partitioned and concatenated ICA.

Part 1: Identification of highly repeatable components based on correlation-based tensor clustering (CBTC).

Part 2: Proposal of the randomly partitioned and concatenated ICA (RPC-ICA) to improve the estimation accuracy.

Part 3: Removal of the back-projected results of the estimated components from the matrix to be decomposed, then estimate new components from the residual data.

Part 4: Application of tensor clustering on the results estimated under different block sizes, with components that are consistently recovered defined as the final output of the IS-ICA algorithm.

#### 2.1.1. Iterative extraction of highly repeatable components

The CBTC algorithm (Hu et al., 2019) assesses ICA component repeatability across both spatial and temporal dimensions. For the *l*-th decomposition, the matrix to be decomposed **X**_(*l*)_ ∈ ℝ ^*T*×*V*^ is processed multiple times using the same ICA algorithm with the same parameters. The time course and spatial map of each decomposed component are back-projected to form a rank-one matrix:

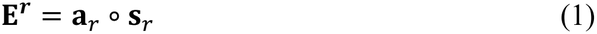

The rank-one matrix **E**^***r***^ represents the back-projection result corresponding to the *r*-th independent component. **a**_*r*_ denotes the time course of the *r*-th component, and **s**_*r*_ represents its spatial distribution. Then, hierarchical clustering is performed on these matrices to assess the repeatability of the extracted components. After clustering, the repeatability of the components is quantified using a stability index (SI), defined as the difference between the average intra-class similarity and average inter-class similarity. Components with SI higher than the threshold are defined as highly repeatable components, and are denoted by **S**_*repeatable*_ ∈ ℝ^M×V^, where *M* represents the number of highly repeatable components. Finally, **S**_*repeatable*_ serves as a reference input for the randomly partition concatenated ICA algorithm. If no highly repeatable components are identified, the IS-ICA algorithm terminates.

#### 2.1.2. Random partition concatenated ICA

Compared to conventional ICA, the RPC-ICA algorithm satisfies the positive definiteness requirement by partitioning the data into blocks instead of reducing the dimension. This strategy mitigates the risk of inaccurate signal source estimation resulting from improper dimensionality reduction. Subsequently, the ICA-R algorithm (Lin et al., 2007; Lu and Rajapakse, 2005) is employed to reintegrate the source signal information between blocks. The ICA algorithm assumes that the variables within the data to be decomposed are independent and identically distributed. This fundamental property permits the random permutation of the temporal order of the *T* time points, which we employ to avoid the impact of data partitioning on the results. The RPC-ICA algorithm is implemented in the following steps:

First, the order of T time points is randomly shuffled to generate the matrix for decomposition, denoted as **X**_*RPC*_, which is then divided into *K* blocks:

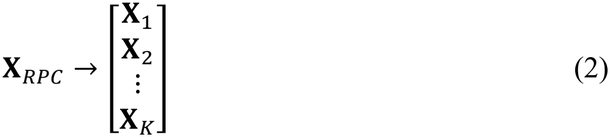

Each block 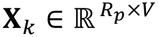 and the variables *K* 、 *R*_*p*_ 、 *T* satisfy the following relationship *R*_*p*_ × *K* ≤ *T*. Any remaining time points that cannot be evenly distributed into a complete block are discarded. For each block **X**_*k*_, it is concatenated with **S**_*repeatable*_, then the combined matrix is fed into ICA-R for joint decomposition. The model order is *R*_*p*_ + *M*, and no form of data dimensionality reduction is performed in this process. Subsequently, the similarity between each estimated component and **S**_*repeatable*_ is calculated. The original **S**_*repeatable*_ is replaced with the component exhibiting the highest similarity. This process iterates until all blocks have been processed. The final iteratively updated **S**_*repeatable*_ is the spatial map of the components estimated by the RPC-ICA algorithm, represented by **S**_*RPC*_ ∈ ℝ ^*M*×*V*^. The schematic diagram of the RPC-ICA algorithm is shown in Fig. 2B.

**Fig. 2.**
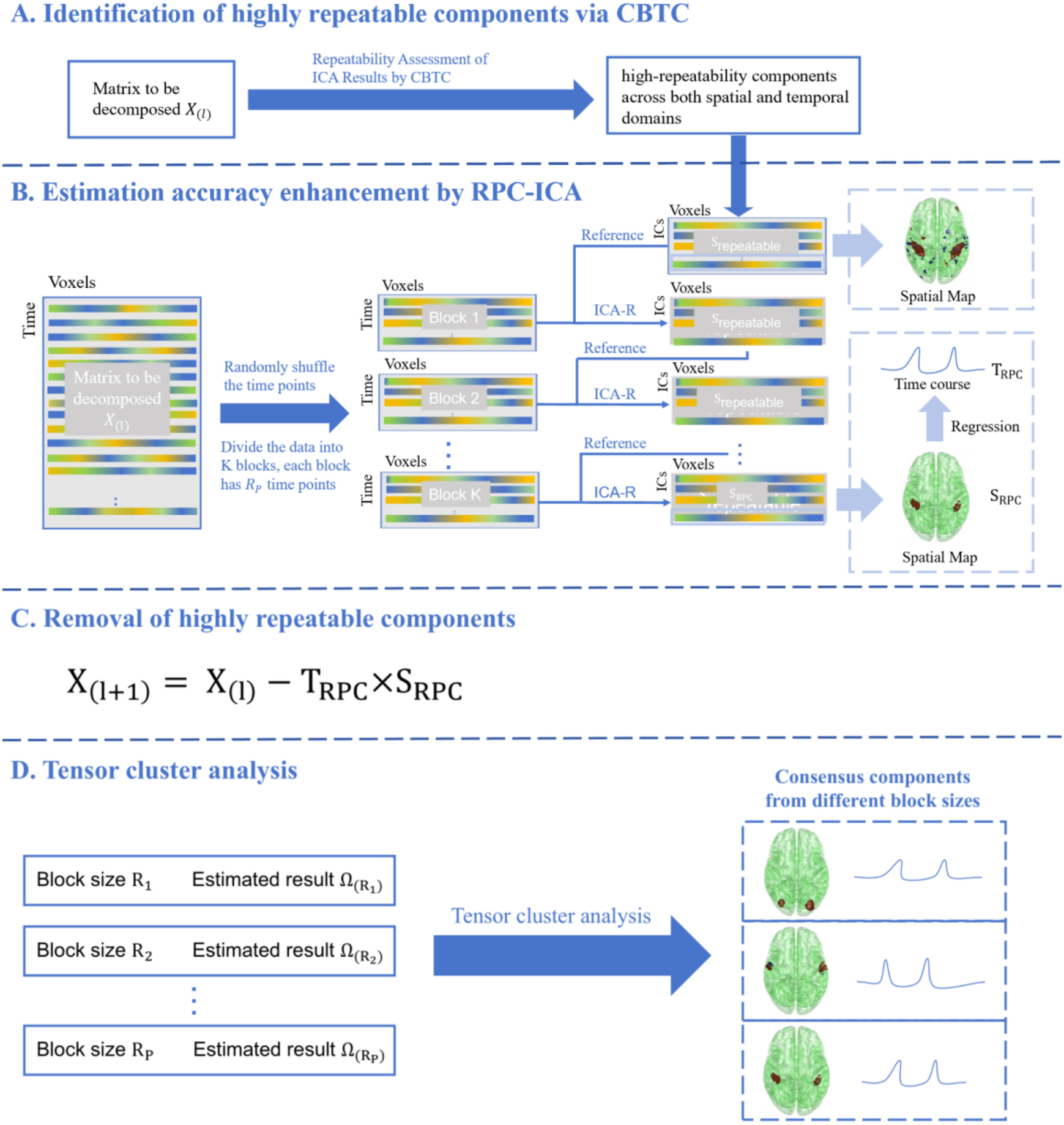
Details of iterative subtraction ICA algorithm. A Identification of highly repeatable components via correlation-based tensor clustering (CBTC). B Estimation accuracy enhancement by random partition concatenated ICA (RPC-ICA). C Removal of highly repeatable components. D Tensor clustering analysis is employed to identify and extract the components that remain consistent across different block-size parameter settings.

#### 2.1.3. Estimated component removal

As illustrated in Fig. 2, the back-projected component is first removed from the fMRI data for decomposition. Subsequently, new components can be estimated from the residual data. The component removal can be expressed by the following formula:

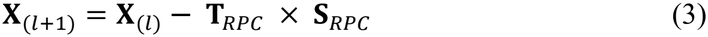

where **S**_*RPC*_ and **T**_*RPC*_ are the spatial maps and time courses of independent components estimated by the RPC-ICA algorithm.

There are various methods for reconstructing time courses in the ICA algorithm (Erhardt et al., 2011). Unlike the conventional ICA process, the computation of an unmixing matrix is not feasible in the IS-ICA algorithm. Moreover, Allen pointed out in a previous study (Allen et al., 2012) that if PCA is not used for dimensionality reduction before calculating ICA (for example, PCA is only used for rotation and data whitening), the back-projection algorithm and the dual regression algorithm have the same effect in the reconstruction of the time courses. Therefore, in this study, we use the first stage of the dual regression algorithm to calculate time courses, denoted as **T**_*RPC*_ ∈ ℝ ^*T*×*M*^ (Nickerson et al., 2017). The process of calculating **T**_*RPC*_ can be represented by the following formula:

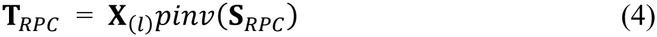

**X**_(*l*)_ represents the fMRI matrix to be decomposed at the *l*-th iteration. *pinv*(⋅) denotes the pseudoinverse operator. After subtraction, the IS-ICA algorithm proceeds to estimate new highly repeatable components from the residual data. Crucially, this step excludes information from previously estimated components, thereby enabling the extraction of more components. Formula (4) can also be used to estimate the time courses of each subject, where **X**_(*l*)_ is replaced by the fMRI data of each subject after preprocessing. In this way, **T**_*RPC*_ represents the subject’s time courses corresponding to the spatial maps of the brain networks **S**_*RPC*_.

#### 2.1.4. Tensor clustering analysis of results with different block sizes

In the IS-ICA algorithm, when the data are divided into blocks, the size of each block is challenging to determine. In practice, prior experience in applying ICA to fMRI data can guide the selection of the block size range. In theory, however, due to the subtraction step, this parameter does not carry the same weight as the model order selection for ICA in fMRI decomposition. Therefore, to identify components that are consistently recovered across different block sizes {*R*_1_ *R*_2_… *R*_*p*_}, we employ tensor clustering to analyze the estimated highly repeatable components. The components estimated under block size *R*_*p*_ are:

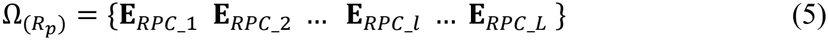

where **E**_*RPC*_*l*_ is obtained by back-projecting the spatial map and time course from the *l*-th decomposition. Under different block sizes, the obtained components are 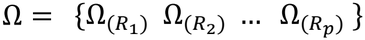. The CBTC algorithm is then applied to cluster these components. The number of clusters is determined by the Davies–Bouldin indicator *DB* (Bezdek and Pal, 1998), which is computed as:

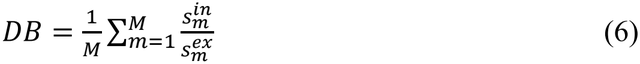

where 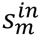 represents the average intra-class distance within the same class *m*, and 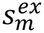 represents the average inter-class distance between samples in class *m* and all other clusters. Smaller values of *DB* indicate better clustering results. The cluster centroid is the result estimated by the IS-ICA algorithm. The final spatial maps and time courses estimated by the IS-ICA algorithm are denoted as **S**_*subtraction*_ and **T**_*subtraction*_.

### 2.2. Simulations

#### 2.2.1. Experimental design

Simulated data were generated to validate the information loss of source signals in PCA dimensionality reduction and test the effectiveness of the IS-ICA algorithm. We used the MATLAB toolbox SimTB (Erhardt et al., 2012) to generate simulated data. In SimTB, we treated data consistent with the spatial ICA assumption as source signals. The mixed signals were represented as a linear combination of time courses (TCs) and spatial maps (SMs) of source signals. For each subject *i* = 1, …, *M*, we constructed *R* components, each consisting of an SM and its corresponding TC. In this simulation, the simulated data included *M* = 10 subjects and *R* = 29 source signals. The SM included *V* = 148 × 148 voxels, the TC was a sequence of *T* = 150 time points, and the repetition time (TR) was 2s/sample. Rician noise with a randomly selected contrast-to-noise ratio (CNR) from a uniform distribution was added to each time course for every subject (mean ± standard deviation: 0.32 ± 0.23). Simulated source signals are shown in Fig. 3. Activated regions of the brain network were identified as voxels where the standardized absolute value was greater than 2.3. The spatial extent of each network was quantified by the number of voxels within its activated regions. The whole brain mask size was 16936 voxels for each subject. The data for ICA decomposition **X** ∈ ℝ ^1500×16936^ were the simulated data temporally concatenated across different subjects.

**Fig. 3.**
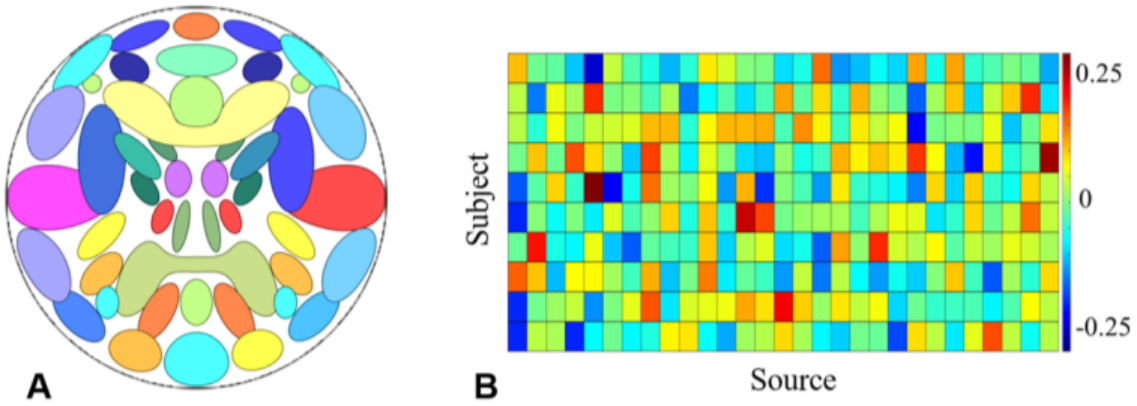
Ground truth spatial sources signal used in the simulation. A Spatial distribution of 29 signal sources. Each colored area represents the spatial map of one distinct source. B Spatial rotation of each subject and each source. Each cell represents the spatial rotation of a given source for a given subject.

#### 2.2.2. Information loss in PCA dimensionality reduction

In order to investigate whether the PCA components of the noise space contain information about the source signals, we proposed a method termed “pseudo ICA” for simulated data. The procedure for this algorithm is as follows. First, PCA decomposes the data matrix **X** to obtain the principal component **U**∈ℝ ^1500×16936^. The algorithm then computes the spatial correlation coefficient matrix **C** ∈ ℝ ^29×1500^ between SM and all principal components **U**. After selecting the model order *R*, it defines the signal space **U**_***s***_ ∈ ℝ ^*R*×16936^ as the top *R* principal components with the highest energy. Using the first *R* columns of **C** as the unmixing matrix **C**_***s***_ ∈ ℝ^29×*R*^, the independent components estimated by pseudo ICA are:

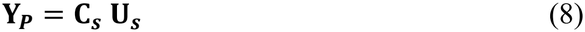

where **Y**_***P***_ ∈ ℝ^29×16936^ represents the component matrix estimated by pseudo ICA. Each row of **Y**_***P***_ represents a component estimated by pseudo ICA. The order of the component matrix is exactly the same as the order of the source signal matrix. Therefore, the pseudo ICA algorithm can investigate the impact of the number of PCA components on the accuracy of the estimation results and avoid the limitation of independence between components. For this simulation, we defined each row of **C** as the information that each principal component explains about a given source. Thus, the information of each component regarding the source signals was represented by the average across its rows.

#### 2.2.3. Fidelity of estimated components

This study assessed the fidelity of the estimation in terms of both the quantity and accuracy of the extracted components. We quantified the accuracy of the estimated brain network by calculating the average correlation coefficient across subjects, between the estimated time courses and spatial maps of the brain networks and the source signals. Assume that when the parameter is selected as *R, N* components can be estimated. For a certain (*n*) estimated ICA component, the spatial map of it after standardization can be expressed as 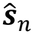, and the time course after standardization for subject *m* can be expressed as 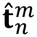. For subject *m*, the spatial map of the corresponding source signal after standardization can be expressed as 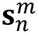, and the time course after standardization can be expressed as 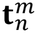. Then the accuracy of the estimation result was calculated by:

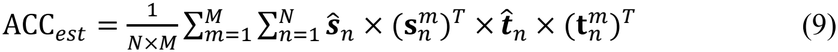

where *M* represents the total number of subjects. To this end, we compared the estimation accuracy of three methods: conventional ICA, IS-ICA before RPC-ICA, and IS-ICA followed by RPC-ICA. This comparison was conducted at parameters of 20, 30, 40, and 50. For the conventional ICA algorithm, this parameter represents the model order, which is the number of components to extract. For the IS-ICA algorithm, this parameter represents the size of each block when calculating in blocks. We also tracked changes in the estimation accuracy of RPC-ICA in terms of “concatenation of blocks” when the size of block is 30 time points.

To evaluate the number of estimated brain networks by IS-ICA, we compared the number of stable components, effective brain networks, and technical artifacts of each iterative subtraction under block sizes of 20, 30, 40, and 50. Stable components were defined as components whose SI is greater than 0.9. For the simulation, effective brain networks referred to components that can be matched to a corresponding source signal, while all remaining components were classified as technical artifacts.

#### 2.2.4. Performance across different SNR levels

We compared the performance of IS-ICA, MELODIC, and GIFT across different signal-to-noise ratio (SNR) levels in terms of the number of estimated brain networks and estimation accuracy. The simulated data were generated with SNR values covering the 0.1-20 dB range observed in real fMRI data (Welvaert and Rosseel, 2013). Specifically, MELODIC employs the PICA algorithm based on FastICA (Beckmann and Smith, 2004b), while both GIFT and IS-ICA utilize the FastICA algorithm. In MELODIC and GIFT, the model order is set equal to the number of source signals (29 in the simulated data). IS-ICA uses the results of tensor clustering performed on estimated components with block sizes of 20, 30, 40, and 50 to represent the final estimated components. The estimation accuracy was calculated using Equation (9). The number of estimated brain networks was defined as the count of components that exhibited a correlation coefficient above 0.5 with their corresponding source signal and were visually confirmed as originating from the same source.

### 2.3. Evaluation on *in-vivo* fMRI data

#### 2.3.1. Evaluation on the HCP dataset

HCP dataset was utilized to validate the information loss of source signals in PCA dimensionality reduction and assess the effectiveness of the IS-ICA algorithm. To select high-quality samples of healthy subjects, we applied the screening criteria from a prior study (Janes et al., 2020). A total of 373 healthy subjects were retained for analysis. For each subject, we selected the first resting-state scan sequences acquired with the left-to-right phase encoding direction. All fMRI data were preprocessed using the following steps. First, standard preprocessing was performed. This included motion correction, distortion correction, and high-pass filtering, followed by spatial registration of all data to the MNI standard space (Glasser et al., 2013). Next, nuisance regression was conducted to remove 24 head motion parameters. These parameters comprised six rigid-body motion estimates, their derivatives, and the squares of all 12 values. Finally, ICA was applied to denoise the data (Griffanti et al., 2014; Salimi-Khorshidi et al., 2014).

To evaluate whether information loss occurs during the dimensionality reduction process in conventional ICA, we calculated the explained variance ratio at different model orders. The information used by the conventional ICA algorithm consists of the first *R* PCA components. When using PCA for dimensionality reduction, the following formula can be used to calculate the ratio of variance explained by conventional ICA:

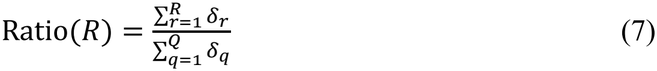

where *R* is the model order, and *Q* is the rank of the matrix for decomposition.

To further validate IS-ICA, we assessed its performance across three key perspectives. First, we evaluated the enhancement of non-Gaussianity in estimations, given that ICA assumes that the source signals have non-Gaussian distributions (Hyvärinen, 2013). To verify the improvement, the kurtosis value of components estimated by IS-ICA is calculated versus conventional ICA. Second, we evaluated the fidelity of estimated brain networks in terms of the spatial maps and energy of estimated brain networks. As for the spatial maps, we compared the spatial maps of the estimation results before and after RPC-ICA in each iteration to verify that RPC-ICA in IS-ICA improves the estimation accuracy. The observed enhancements of spatial maps constitute direct evidence of the improved accuracy. As for the energy of estimated brain networks, we calculated the energy magnitude of the back-projected results obtained by IS-ICA for each iteration subtraction. For each independent component, back-projecting its spatial map and time course produces a rank-one matrix. The energy of this rank-one matrix is represented by the variance of its vectorized form. Third, we investigated the robustness of IS-ICA compared with conventional ICA. This involved testing the impact of threshold for displaying spatial distribution of brain networks and model order on the results.

#### 2.3.2. Evaluation on the ABIDE II dataset

Since the ABIDE II dataset is specifically focused on autism spectrum disorder (ASD), we assessed the value of the IS-ICA for clinical applications on this dataset compared with group-information guided ICA (GIG-ICA) (Du and Fan, 2013). All these data were preprocessed using the DPARSF toolbox from DPABI (Yan et al., 2016). The standard pipeline included the following steps: removal of the first five time points, slice timing correction, head motion correction, co-registration of functional images to the individual structural image, spatial normalization to the MNI space, spatial smoothing with a 4mm full-width at half-maximum (FWHM) Gaussian kernel, and band-pass temporal filtering (0.01–0.1 Hz). For subjects with poor alignment between functional and structural images, manual adjustments were performed, followed by reprocessing of the subsequent normalization and preprocessing steps. We then conducted secondary screening on the preprocessed data, excluding subjects with head motion > 2 mm or low SNR (SNR in real fMRI data typically ranges from 0.1 to 20 dB). This led to a final sample of 535 subjects. Furthermore, age is a critical factor in ASD research. Brain function differs across age groups in individuals with ASD (Lever and Geurts, 2016). Therefore, we stratified subjects by age into three groups, as detailed in Table 1: 6-12 years (ASD *N* = 65 ; Controls *N* = 65), 13-19 years (ASD *N* = 50; Controls *N* = 27), and over 20 years (ASD *N* = 47; Controls *N* = 66).

**Table 1.** Distribution of subjects across age groups.

|  | Age6-12 | Age13-19 | Age20+ |
|---|---|---|---|
| ASD | 65 | 50 | 47 |
| CON | 65 | 27 | 66 |

Note: ASD means the group of ASD subjects, CON means the group of typical controls.

Following preprocessing, brain networks were estimated using both IS-ICA and GIG-ICA. For each estimated network, we computed the amplitude of low frequency fluctuations (ALFF) and functional connectivity (FC). Then, we identified inter-group differences in brain networks among the three age groups. Finally, their correlations with behavioral rating scales were calculated to validate their value for clinical applications.

As for ALFF analysis, our study first calculated the ALFF (Jing et al., 2013) for each subject. A general linear model (GLM) was then applied to regress out the effects of age, sex, full IQ standard score (FIQ), and scanning site. Next, a two-sample t-test was conducted on the brain networks between the ASD and CON groups to identify inter-group significant components. Finally, the ALFF values on brain networks with significant inter-group differences were analyzed by ANOVA with the total social responsiveness scale (SRS) as well as the five SRS subscale scores for the three age groups of ASD and CON subjects. Five SRS subscale scores include social awareness, social communication, social cognition, social motivation, and ASD behavior.

As for FC analysis, we first calculated the static functional connectivity for each subject and used Fisher z-transformation to transform it into a Z-score. GLM was then applied to regress out the effects of age, sex, FIQ, and scanning site. Subsequently, a two-sample t-test was conducted between the ASD and CON groups on the brain network, followed by false discovery rate (FDR) correction. Then the result was considered statistically significant when the corrected p-value was less than 0.05. Finally, the effectiveness of the identified significant brain networks was assessed by comparing them with existing research findings.

## 3. Results

### 3.1. Simulations

#### 3.1.1. Information loss in PCA dimensionality reduction

Ideally, applying PCA for dimensionality reduction serves to retain all information related to the signal sources, with the additional benefit of effective noise removal. However, as shown in Fig. 4A, regardless of the dimensionality reduction method used, while high-energy PCA components did show high correlation with the source signals, it was observed that many low-energy components still exhibited remarkably high correlations, such as the component around the 200th index in Fig. 4A(a), the component around the 100th index in Fig. 4A(b), and the component around the 200th index in Fig. 4A(c). Critically, since the model order is selected based on the PCA step, even if the model order is set to 29 (exactly equal to the number of source signals in the simulated data), significant information about the source signals still would be lost.

**Fig. 4.**
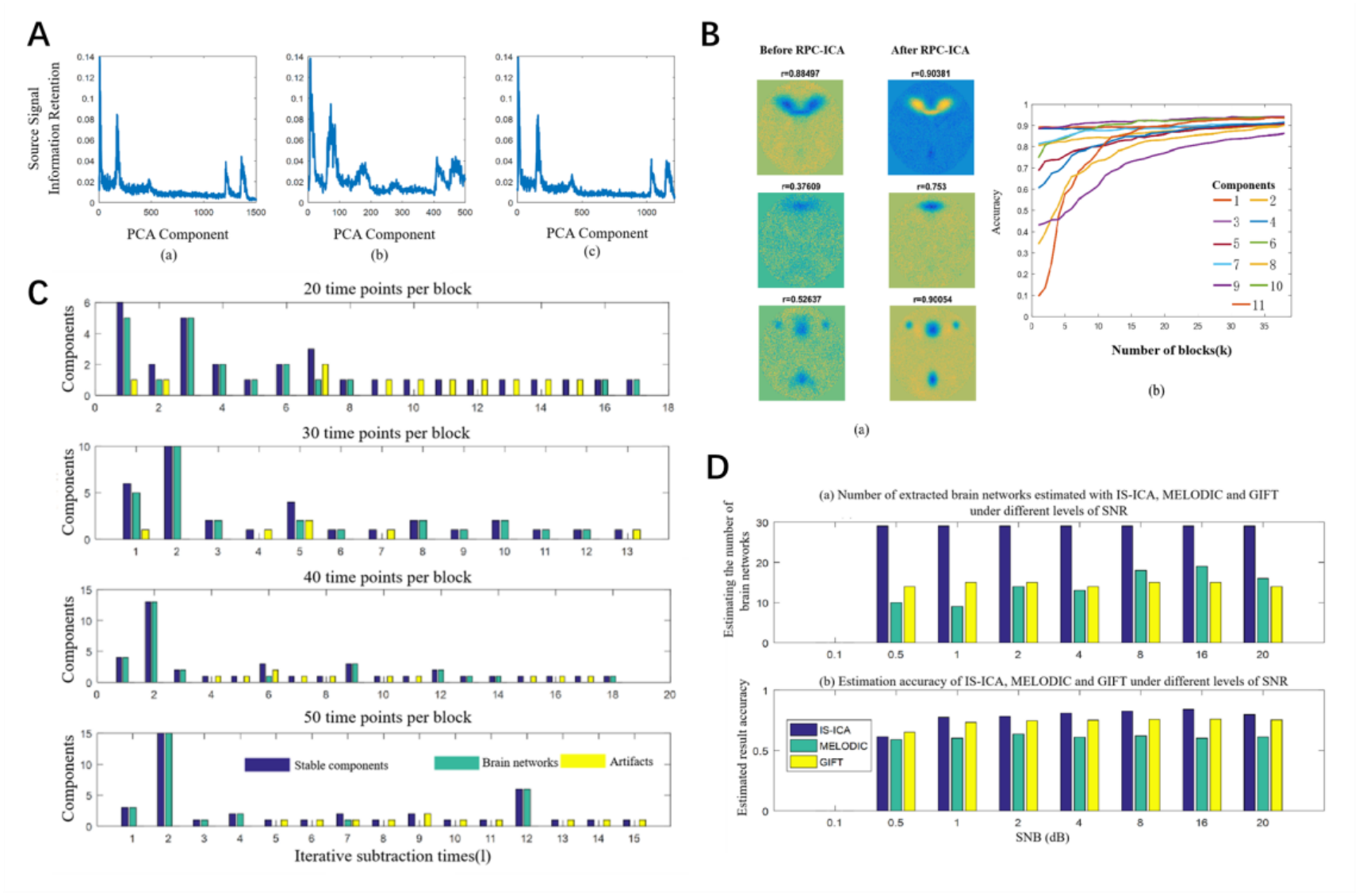
Simulation results. A Retained source signal information across PCA components. The retained information is quantified as correlation coefficient between the spatial maps of source signals and PCA components. Three subplots correspond to different PCA implementations: (a) direct concatenation of subject data; (b) two-step PCA, with the first 50 principal components selected in the subject-level PCA; and (c) two-step PCA, with 90% explained variance components selected in the subject-level PCA. B Effectiveness of RPC-ICA in terms of “concatenation of blocks” when the size of block is 30 time points. (a) Comparison of estimation accuracy of spatial distribution between before and after the RPC-ICA application. Colored areas represent the spatial maps of estimations. *r* indicates the value of the correlation coefficient between spatial distribution of estimation and source signal. (b) Increasing of estimation accuracy as involving of more blocks. Solid lines in different colors denote different components. C The number of components estimated at each iterative subtraction step. D Performance of IS-ICA versus conventional ICA methods across SNR levels. We evaluated IS-ICA, MELODIC, and GIFT in terms of (a) the number of extracted brain networks and (b) estimation accuracy.

#### 3.1.2. Fidelity of estimated components

A comparison of simulation results between conventional ICA and IS-ICA is shown in Table 2. When the parameter was set to 20, conventional ICA estimated only 8 brain networks, while IS-ICA estimated 20 brain networks. Moreover, IS-ICA achieved the accuracy of 0.8 for 20 estimated components, demonstrating a significant improvement over the 0.71 accuracy of the conventional ICA and the 0.60 accuracy of IS-ICA before RPC-ICA. Similar conclusions could be drawn under other parameters (30, 40, 50). Clustering analysis was performed using the CBTC algorithm on estimation results for block sizes of 20, 30, 40, and 50. The *DB* index reached its minimum value when the number of clusters was set to 44. As shown in Table 2, when the number of clusters was set to 44, all 29 source signals could be accurately estimated with an estimation accuracy of 0.77. By applying correlation analysis with source signals and conducting component-wise visual inspection to the remaining 15 components, we identified 12 as motion-related components and 3 as noise components. All these simulation results demonstrate that IS-ICA can estimate more highly repeatable components with higher accuracy compared with conventional ICA.

**Table 2.** Comparison of simulation results between traditional ICA and Iterative subtraction ICA.

| Parameter selection | Number of estimated components |  | Accuracy before RPC-ICA | Number of brain networks (Accuracy) |  | Number of noise components |  |
|  | C-ICA | IS-ICA | IS-ICA | C-ICA | IS-ICA | C-ICA | IS-ICA |
|---|---|---|---|---|---|---|---|
| 20 | 20 | 31 | 0.60 | 8<br>(0.71) | 20<br>(0.80) | 12 | 11 |
| 30 | 30 | 33 | 0.61 | 11<br>(0.69) | 27<br>(0.77) | 19 | 6 |
| 40 | 40 | 39 | 0.60 | 12<br>(0.71) | 28<br>(0.77) | 28 | 11 |
| 50 | 40 | 33 | 0.62 | 10<br>(0.71) | 28<br>(0.78) | 40 | 5 |
| Clustering results | - | 44 | - | - | 29<br>(0.77) | - | 15 |

Note: C-ICA: conventional ICA algorithm; IS-ICA: Iterative Subtraction ICA algorithm; for the conventional ICA algorithm, the parameter selection column indicates the model order. For the IS-ICA algorithm, the parameter selection column indicates the number of time points per block. The clustering results indicate the results of clustering analysis of the estimated components of the IS-ICA algorithm for block sizes of 20, 30, 40, and 50.

Fig. 4B illustrates the effectiveness of RPC-ICA in terms of block concatenation when the size of the block is 30 time points. Fig. 4B(a) shows a comparison of the estimation accuracy of spatial maps between before and after RPC-ICA application. With the application of RPC-ICA, the accuracy of spatial distribution has been significantly enhanced. Fig. 4B(b) shows an increase in estimation accuracy as more blocks are involved. These results indicate that RPC-ICA can effectively avoid inaccurate source signal estimation caused by PCA dimensionality reduction.

Fig. 4C shows the number of stable components, effective brain networks, and technical artifacts of each iterative subtraction under block sizes of 20, 30, 40, and 50. Stable components are defined as highly repeatable components, and effective brain networks are defined as those IS-ICA components that can be mapped to corresponding source signals. For a block size of 20 time points, the first 8 iterations of subtractions estimated highly repeatable components. From the 9th to the 15th subtraction, although highly repeatable components could still be estimated, these components were not the brain networks but rather technical artifacts derived from the computational process. Subtracting the back-projected results of these components served to denoise the data, enabling the estimation of lower-energy components in the 16th and 17th iterative subtractions. The same effect occurred across all tested block sizes of 30, 40, and 50. Therefore, based on the same FastICA, the computational framework of IS-ICA can estimate more source signals compared to the conventional ICA.

#### 3.1.3. Performance across different levels of SNR

Fig. 4D shows the comparison of the performance of IS-ICA, MELODIC, and GIFT across different levels of SNR. Fig. 4D(a) shows the number of extracted brain networks estimated with IS-ICA, MELODIC, and GIFT across different SNR levels. Regardless of the SNR setting, IS-ICA estimated a significantly larger number of brain networks than both MELODIC and GIFT. Fig. 4D(b) shows the estimation accuracy of IS-ICA, MELODIC, and GIFT under different levels of SNR. In most cases, IS-ICA was observed to outperform MELODIC and GIFT in terms of estimation accuracy. These simulation results demonstrate that IS-ICA can estimate more brain networks with higher accuracy under different SNR levels.

### 3.2. Results on *in-vivo* fMRI data

#### 3.2.1. Explained variance of estimated brain networks

Fig. 5A shows the explained variance under different model orders. Explained variance represents the proportion of the variance effectively utilized by the ICA algorithm. When applying conventional ICA to the HCP dataset, the explained variance remains below 20% at a model order of 100 and fails to exceed 60% even when the model order is raised to 400. This indicates that over 40% of the variance is discarded during data dimensionality reduction, thereby leading to the inaccuracy of the current ICA algorithm in brain network estimation. Thus, it is essential to use RPC-ICA algorithm to enhance the accuracy of estimation.

**Fig. 5.**
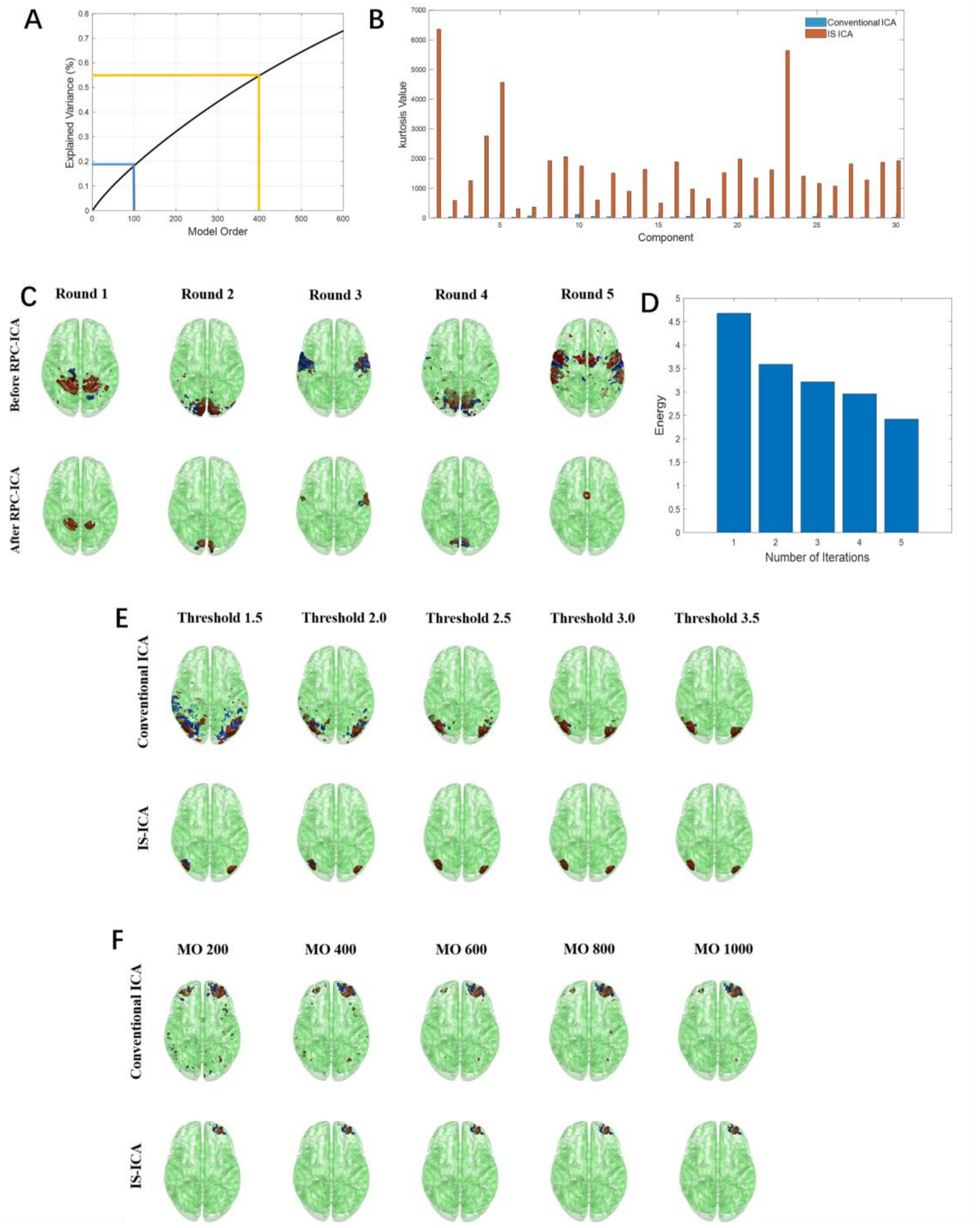
Results of evaluation on the HCP dataset. A Explained variance of conventional ICA under different model orders. B Performance of IS-ICA versus conventional ICA on the non-gaussian of estimated brain networks. C Superior spatial maps of components with RPC-ICA. Each column compares the spatial maps of components before and after applying RPC-ICA within the corresponding iterative subtraction round. D Effectiveness of IS-ICA for low-energy estimations. Bar chart indicates the energy of estimation results in each of the first five iterative subtraction rounds. E Comparison of estimations of conventional ICA and IS-ICA with different threshold levels. F Comparison of estimations of conventional ICA and IS-ICA with different model order (MO).

#### 3.2.2. Non-Gaussian of estimated brain networks

Fig. 5B shows the comparison of kurtosis of the corresponding estimation from conventional ICA and IS-ICA. As shown in Fig. 5B, the components estimated by the IS-ICA algorithm exhibit higher kurtosis, indicating stronger non-Gaussianity and conforming more closely to ICA’s assumptions.

#### 3.2.3. Fidelity of estimated brain networks

Fig. 5C shows a comparison of results before and after applying RPC-ICA at each iterative subtraction run. It can be observed that for the same component, the spatial maps of estimation after applying RPC-ICA exhibit better inter-hemispheric symmetry, clearer spatial distribution, and reduced noise points. Such improvement is attributed to the RPC-ICA algorithm in IS-ICA. This algorithm significantly improves estimation accuracy, resulting in more precise outcomes.

Fig. 5D shows the energy of the estimation results of each iterative subtraction run. It can be observed that the IS-ICA algorithm first estimated components with higher energy. After subtracting the back-projected results of these estimated components, components with lower energy could then be estimated from the residual data. As the number of iterative subtractions increases, the energy of the estimated components gradually decreases.

#### 3.2.4. Parameter sensitivity to estimated brain networks

Fig. 5E shows a comparison of the estimations of conventional ICA and IS-ICA, each applied with different threshold levels of 1.5, 2.0, 2.5, 3.0, and 3.5. Threshold is utilized for displaying spatial distribution of brain networks. For the conventional ICA algorithm, selecting different thresholds can lead to significant variations in spatial maps. In contrast, the IS-ICA algorithm remains highly consistent spatial maps even when different thresholds are selected. Therefore, IS-ICA is highly insensitive to threshold selection.

Fig. 5F shows a comparison of estimations of the conventional ICA algorithm and IS-ICA algorithm, each applied with different model orders of 200, 400, 600, 800, and 1000. For the conventional ICA algorithm, selecting different model orders can lead to significant variations in spatial maps of estimations. This can be attributed to the use of different proportions of variance when estimating ICA components with different model orders. In contrast, the IS-ICA algorithm employs the RPC-ICA algorithm to improve estimation accuracy, resulting in minimal variation in results across different model orders.

#### 3.2.5. Clinical application

To compare the performance of IS-ICA and GIG-ICA for clinical application, we calculated ALFF and FC for estimated brain networks using ABIDE II dataset, identified inter-group differences across three age groups, and correlated these measures with SRS scores. Fig. 6 shows the brain networks with intergroup differences (P < 0.001) in ALFF and significant correlations with SRS scores between the ASD and CON groups across three age groups. In the 6-12 age group, both GIG-ICA and IS-ICA identified higher ALFF values in the thalamus and anterior cingulate gyrus in the ASD group compared to the CON group. IS-ICA also identified higher ALFF values in the lingual gyrus, calcarine gyrus, parahippocampal gyrus, and caudate nucleus in the ASD group compared to the CON group. In the 13-19 age group, only IS-ICA identified lower ALFF values in the orbitofrontal cortex and higher ALFF values in the superior temporal gyrus in the ASD group compared to the CON group. GIG-ICA didn’t identify the brain networks with intergroup differences in ALFF and significant correlations with SRS scale scores. In the over-20 age group, GIG-ICA identified lower ALFF values in the inferior frontal gyrus in the ASD group, while IS-ICA identified higher ALFF values in the thalamus, lingual gyrus, and superior parietal gyrus compared to the CON group. Among them, the ALFF values in the orbitofrontal cortex and inferior frontal gyrus were negatively correlated with the SRS subscale, while the ALFF values in the other regions were positively correlated with the SRS subscale.

**Fig. 6.**
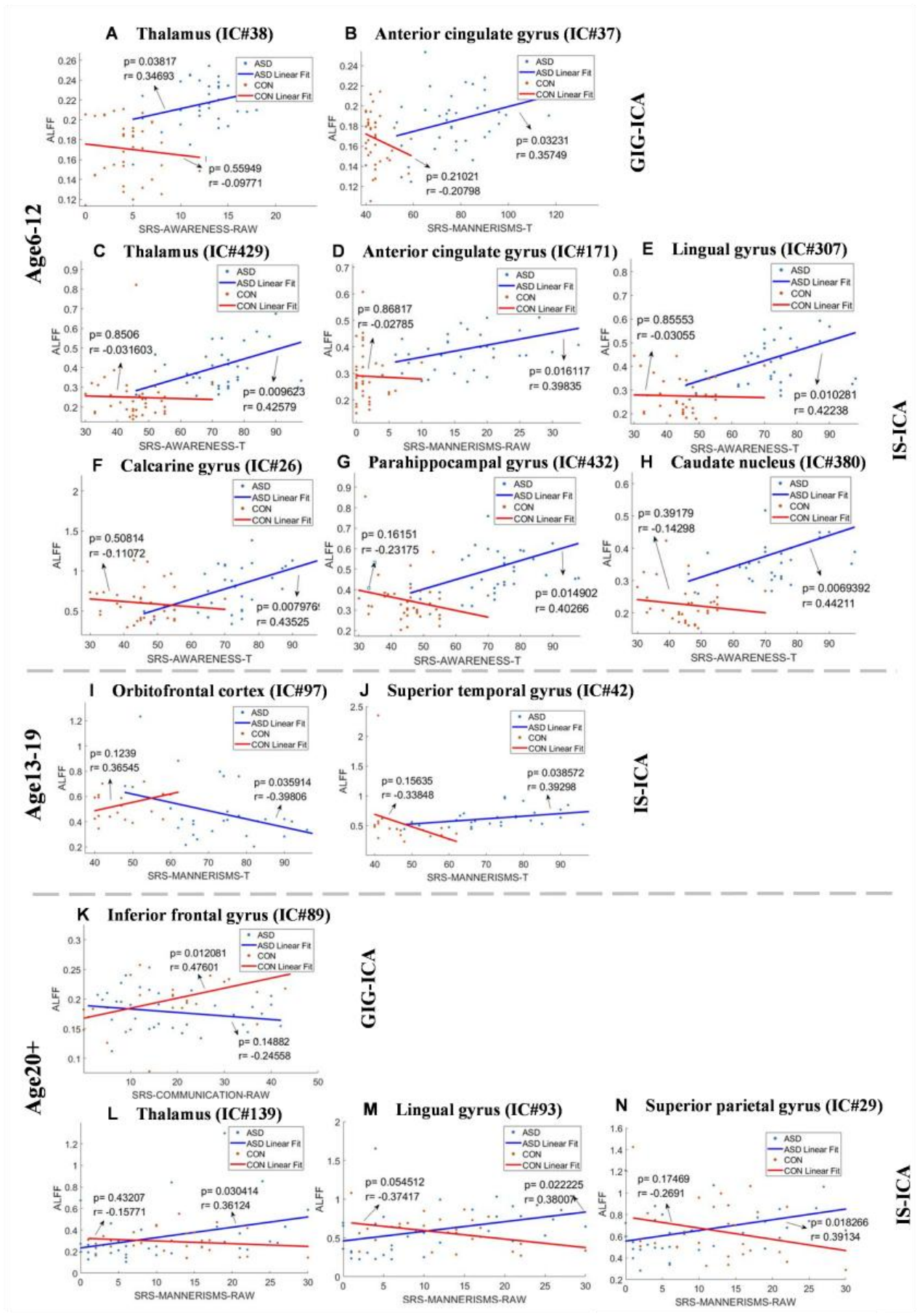
Intergroup ALFF differences for GIG-ICA and IS-ICA. This figure summarizes results from three age groups: 6-12 age group (A-H), 13-19 age group (I-J), and over 20 age group (K-N). We compared the results from GIG-ICA algorithm (A, B, K) and IS-ICA algorithm (C-H, I-J, L-N) across different age groups. Each blue dot in subfigures represents one ASD subject, and each red dot represents one typical control (CON). Solid lines represent the correlation between the ALFF and SRS subscale scores within the brain networks exhibiting intergroup differences (ASD vs. CON, P < 0.001). Blue and red lines correspond to the ASD and CON groups, respectively. Each subfigure title represents the brain network name and its associated independent component number.

Fig. 7 shows a comparison of IS-ICA and GIG-ICA for identifying intergroup differences in functional connectivity. These maps were generated by BrainNet viewer toolbox (Xia et al., 2013). For convenience of expression, if the brain network corresponding to the component is a bilateral brain network, it is represented by the peak voxel coordinates of one hemisphere. Those marked with L or R are unilateral brain networks, and those not marked with L or R are bilateral brain networks. The size of each node is the same, and the nodes located in the same brain area are the same color. The connection thickness between nodes is the same, and the connection values corresponding to different colors are shown in the color bar in the lower right corner, which is expressed as the quotient of the mean Z-value of typical controls divided by that of ASD subjects.

**Fig. 7.**
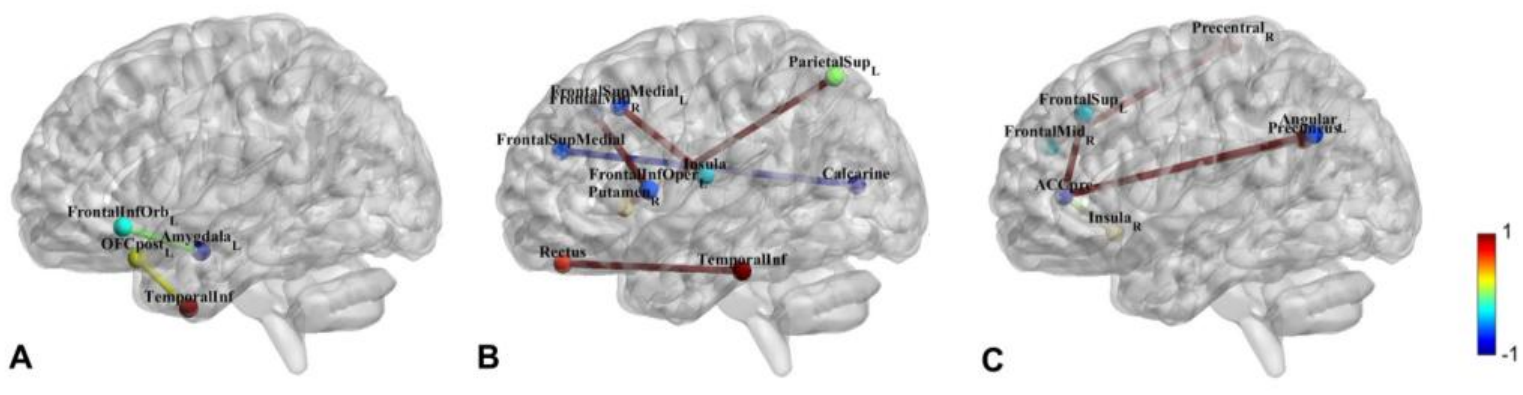
Comparison of IS-ICA and GIG-ICA for identifying intergroup differences in functional connectivity. A Results from IS-ICA for the 6-12 age group. B Results from IS-ICA for the over-20 age group. C Results from GIG-ICA for the over-20 age group. Brain networks labeled L or R are unilateral, whereas those without this designation are bilateral. Nodes represent brain networks estimated by ICA, with those belonging to the same anatomical brain region colored identically. Edge color represents functional connectivity strength, calculated as the quotient of the mean Z-value of typical controls divided by that of ASD subjects.

In the 6-12 age group, GIG-ICA did not identify any functional connections with significant intergroup differences. As shown in Fig. 7A, IS-ICA identified two functional connections with intergroup differences: one linking the amygdala and pars orbitalis of the inferior frontal gyrus, and another between the posterior orbitofrontal lobe and inferior temporal gyrus. These enhanced connections exhibited negative activation in the ASD group, whereas the control group displayed substantially weaker connectivity within the same networks. The pars orbitalis of the inferior frontal gyrus, posterior orbitofrontal lobe, and inferior temporal frontal gyrus are all nodes in the default mode network (DMN). Therefore, ASD patients have enhanced internal activation of the DMN compared with healthy subjects, and the DMN is closely related to the amygdala. Reduced DMN connectivity in ASD was also observed by a previous study (Monk et al., 2009). In the 13-19 age group, either GIG-ICA or IS-ICA failed to identify any significant intergroup differences in functional connectivity. This result may be attributed to the relatively small sample size in the 13-19 age group.

In the over-20 age group, both methods identified intergroup differences in functional connectivity. The results of IS-ICA are shown in Fig. 7B. In ASD patients, the calcarine sulcus and superior medial frontal gyrus displayed negative activation, whereas typical controls exhibited positive activation in these regions, albeit with weak intensity in both groups. Compared to typical controls, ASD patients showed weakened functional connectivity between the middle frontal gyrus and pars orbitalis; notably, both groups demonstrated strong negative activation in these regions. Additional connectivity reductions in ASD patients were observed between the superior medial frontal gyrus and insula, between the gyrus rectus and inferior temporal gyrus, as well as between the superior parietal gyrus and putamen. The superior parietal lobule is a node of the dorsal attention network (DAN), and a previous study demonstrated that DAN exhibits greater discriminative power than DMN in distinguishing between individuals with ASD and typical controls (Sun et al., 2021). ASD patients demonstrated a widespread reduction in connectivity across multiple brain networks compared to typical controls.

The results of GIG-ICA in the over-20 age group are shown in Fig. 7C. Analysis revealed several distinct differences in connectivity between ASD patients and typical controls. Specifically, the anterior cingulate cortex showed weakened connectivity with the angular gyrus, superior frontal gyrus, and precuneus, while demonstrating enhanced connectivity with the insula. Additionally, reduced connectivity was observed between the middle frontal gyrus and precentral gyrus in ASD patients. The anterior cingulate cortex and insula are core nodes of the salience network (SN). Previous studies have confirmed that hyperconnectivity within the SN is a reliable imaging biomarker for distinguishing ASD from typical controls (Uddin et al., 2013). Similarly, GIG-ICA results also demonstrated a widespread reduction in functional connectivity across brain networks in ASD patients compared to typical controls.

Therefore, IS-ICA outperforms GIG-ICA in detecting brain networks with intergroup differences in both ALFF and functional connectivity. This indicates that the IS-ICA algorithm not only estimates more brain networks but also captures more ASD-specific functional information within these networks, thereby providing novel insights for establishing objective brain imaging biomarkers for identifying ASD patients.

## 4. Discussion

In this study, we analyzed the reasons for the inaccurate estimations of existing ICA algorithms. Specifically, employing PCA as an fMRI data reduction step before ICA causes a loss of source signal information, which compromises the subsequent decomposition. Motivated by these findings, we proposed IS-ICA to improve estimation accuracy and extract more effective brain networks. In this algorithm, RPC-ICA improves the accuracy of estimation, and the operation of iterative extraction enables the estimation of components with relatively lower energy. Then, using both simulations and fMRI data, we confirmed that PCA dimensionality reduction leads to signal loss and evaluated the performance of our approach. Collectively, these findings demonstrate that IS-ICA outperforms conventional ICA across effectiveness of algorithm improvements, robustness, and clinical application: In terms of algorithmic improvement, IS-ICA significantly enhances estimation accuracy and extracts lower-energy brain networks; In terms of robustness, IS-ICA estimates that better conform to ICA assumptions while demonstrating robustness to spatial threshold and model order selection, along with consistent performance across varying SNR levels; In terms of clinical application, IS-ICA captures more disease-specific neurofunctional characteristics in the extracted brain networks.

IS-ICA estimates a greater number of brain networks with higher accuracy. In conventional ICA, PCA projects the fMRI data into signal space and noise space. The noise space is then discarded to ensure the positive definiteness of the algorithm. Since fMRI data do not strictly satisfy the low-rank assumption, this discarded noise space still retains some information about source signals, leading to compromised accuracy in the subsequent ICA estimation. This limitation has been consistently validated using both simulation (Fig. 4A) and HCP dataset (Fig. 5A). Therefore, in RPC-ICA, we substitute the PCA step for a direct partitioning of the fMRI data into blocks. This strategy preserves more source signal information for the decomposition process. Through the iterative application of ICA-R to each block, the estimation accuracy is progressively improved (Fig. 4B). Moreover, simulation results in Table 2 demonstrate superior accuracy compared to conventional ICA. Cleaner spatial maps observed on the HCP dataset after RPC-ICA application also corroborate these improvements (Fig. 5C).

Furthermore, by iteratively subtracting estimated components from fMRI data, IS-ICA extracts more brain networks. Table 2 illustrates that IS-ICA estimates more brain networks than conventional ICA. Additionally, Fig. 4C shows that estimated components in the initial iterations include some technical artifacts. The removal of these artifacts helps to denoise the data, which in turn allows for the estimation of components in subsequent iterations.

IS-ICA alleviates the challenge of model order selection. Simulation results in Fig. 4A present the average correlation coefficients of PCA components with source signals. These results indicate that the number of components selected (i.e., model order) directly affects the extent of source signal information lost, which in turn results in variations in estimation accuracy. In contrast, RPC-ICA employs a partition strategy coupled with the iterative application of ICA-R to each block, thereby enabling the utility of the source signal information discarded by PCA. Consequently, this approach not only improves estimation accuracy but also mitigates the impact of model order selection. Results from the HCP dataset corroborate that IS-ICA is insensitive to model order selection (Fig. 5F).

In addition to estimating high-energy components, IS-ICA also estimates components with relatively lower energy. For the IS-ICA algorithm, the number of extracted components is inherently data-driven. During ICA decomposition, PCA is first applied for dimensionality reduction by retaining the components with the highest signal energy. Consequently, high-energy components are generally estimated first in the subsequent ICA step, while low-energy components remain within the mixed data and cannot be accurately extracted. By removing the back-projected results of previously estimated components, high-energy components are removed, thereby enabling the subsequent estimation of components with relatively lower energy. Results on the HCP dataset confirm that the energy of the estimated components decreases progressively across iterations in IS-ICA. Results on the ABIDE dataset demonstrate that IS-ICA extracts brain networks containing more functional brain information specific to patients with the disease. This advantage is attributed to its capacity to estimate lower-energy components, which enables IS-ICA to capture disease-specific neurofunctional characteristics that remain undetected by conventional ICA.

Despite these strengths, IS-ICA still has several limitations. IS-ICA requires longer execution time, exhibiting potential for computational acceleration in future implementations. For instance, in MATLAB R2024a, running the IS-ICA algorithm with a block size of 100 on data from 40 subjects (each with 234 time points) required approximately 9 days of computation. This increasing computational time stems from two iterative mechanisms. First, RPC-ICA replaces PCA reduction by an iterative block-based strategy, which inherently increases computational time. Second, the iterative steps of subtracting estimated components and re-computing on the residual data further compound the computational cost. Moreover, the current validation of IS-ICA has been limited to fMRI data. Future research should expand its application to other neuroimaging modalities. Furthermore, the clinical assessment relied exclusively on the ABIDE dataset, necessitating more comprehensive validation to fully ascertain its broader clinical relevance.

## 5. Conclusion

We have proposed IS-ICA in order to preserve more source signal information that is typically lost in conventional ICA. Our approach is highly insensitive to the choice of model order, threshold, and SNR. Compared to conventional ICA, this method also significantly improves brain network extraction, estimating more networks with higher accuracy and capturing more disease-specific neurofunctional characteristics. Collectively, IS-ICA provides a more accurate and reliable tool for estimating brain networks for fMRI data.

## Code availability

The code for the IS-ICA algorithm is publicly available at https://github.com/han-qiqi/IS-ICA.

## Acknowledgements

This work was supported by the China Postdoctoral Science Foundation (Grant No. 2024M750299), the Liaoning Provincial Science and Technology Joint Program (Grant No. 2025-BSLH-050), the Fundamental Research Funds for the Central Universities in Dalian Maritime University (Grant No. 3132024228), and the Huzhou Key Laboratory of Brain Science and Child Learning (Grant No. 2024HNE005).

